# Cellular cryo-electron tomography reveals DRP1 assembly- and activity-dependent remodeling of mitochondrial constrictions

**DOI:** 10.64898/2026.12.05.770861

**Authors:** Pankaj V. Jadhav, Kimberly Edicha, Mark A. Frank, Tumara Boyd, Nitish Dua, Andrew Gustafson, Hamid Rahmani, Philipp Gerloff, Benjamin A. Barad, Danielle A. Grotjahn, Shyamal Mosalaganti

## Abstract

Mitochondrial fission is driven by dynamin-related protein 1 (DRP1), a large GTPase widely proposed to assemble into oligomeric structures that constrict and sever mitochondria. Although *in vitro* structural studies have defined the architecture of DRP1 assemblies, how these assemblies influence the architecture of mitochondrial fission sites in the native cellular environment remains unclear. Here, we combine correlative cryo-fluorescence microscopy with cryo-electron tomography to examine mitochondrial constrictions across distinct DRP1 assembly and activity contexts *in situ*. We find that DRP1-positive mitochondria span a broad range of constriction geometries, indicating that DRP1 puncta are associated with multiple ultrastructural states rather than a single intermediate. Notably, receptor-engaged DRP1 assemblies were enriched at mitochondria with intermediate constrictions, whereas GTP hydrolysis-deficient DRP1 assemblies were enriched at highly constricted membranes. Furthermore, constricted DRP1-positive mitochondria exhibited assembly- and activity-dependent remodeling of both the outer and inner mitochondrial membranes, characterized by reduced intermembrane spacing and pronounced cristae remodeling. Further, we find that ER-mitochondria contact is maintained across mitochondrial constriction diameters, but its proximity and contact area vary with assembly and functional states of DRP1. Together, our findings reveal substantial structural heterogeneity among DRP1-associated mitochondrial constrictions and support a model in which different assembly and activity states of DRP1 alter distinct features of constriction architecture. This work provides an *in situ* ultrastructural framework for understanding the relationship between DRP1 functional states and mitochondrial membrane remodeling during fission.

## Introduction

Mitochondrial fission is a tightly regulated process essential for maintaining mitochondrial morphology, distribution, and quality control. Dysregulation of mitochondrial fission has been implicated in various human diseases, including neurodegeneration, cardiomyopathy, and cancer, underscoring the need to understand the underlying molecular mechanisms of this process^1,2^. Despite its bacterial origin, mitochondrial fission is largely orchestrated by proteins encoded in the nuclear genome and predominantly relies on a complex set of cellular factors. Mitochondrial fission sites are demarcated by endoplasmic reticulum (ER) tubules that wrap around mitochondria and generate local pre-constrictions^3^. These ER-mitochondria contact sites (ERMCS) also facilitate the transfer of regulatory signals, including Ca²⁺, from ER to mitochondria. Contacts with other organelles, such as lysosomes and trans-Golgi network (TGN)-derived vesicles, have also been implicated in the later stages of mitochondrial fission^4,5^. In addition to organelles, cytoskeletal proteins play a vital role in this process. Actin filament polymerization at the constriction site is required for fission^6–8^, and is tightly regulated by regulatory proteins such as mitochondrial Spire1C, arp2/3^9^, cofilin^10^, myosin II^11^, and ER-localized inverted formin 2 (INF2)^12–14^. Additionally, septin filaments localize to mitochondrial constrictions and promote fission^15,16^, and microtubules play a vital role in mitochondrial dynamics by regulating mitochondrial distribution and movement^17,18^.

A key component of mitochondrial fission machinery is the large GTPase, dynamin-related protein 1 (DRP1)^19,20^. DRP1 is recruited to the outer mitochondrial membrane (OMM), where it assembles into higher-order oligomeric structures that drive membrane scission^6,21^. DRP1 recruitment is mediated by ER^22^, actin^6,7,23^, and septin filaments^15,16,24^, as well as mitochondrial adaptor proteins such as Mitochondrial fission factor (MFF) and Mitochondrial dynamics proteins of 49 and 51 kDa (MiD49 and MiD51, respectively)^25,26^. Structural studies of DRP1, both alone and in complex with its receptors or reconstituted membranes, have revealed diverse higher-order assemblies, including linear filaments, locally ordered lattices, arcs, and rings^27–29^. These studies have provided important mechanistic insights into how DRP1 assembly and guanosine triphosphate (GTP) hydrolysis drive membrane remodeling and constriction. Importantly, DRP1 assembly and activity are regulated by mitochondrial receptor engagement^30^, GTP binding and hydrolysis^28,31^, and post-translational modifications^32–34^. A recent study challenged the conventional view of DRP1 recruitment to mitochondrial fission sites and posited that DRP1 oligomers diffuse along the mitochondrial surface before stalling at preconstricted areas, which then evolve into sites of mitochondrial fission^35^. This suggests that, beyond the regulatory mechanisms described above, mitochondrial constriction precedes and plays a vital role in forming fission-competent DRP1 assemblies.

Despite these advances, understanding how changes in DRP1 assembly and activity states influence the local architecture of mitochondrial constriction sites remains limited, largely due to technical constraints. While live-cell fluorescence microscopy has established where and when DRP1 accumulates on mitochondria, it cannot resolve the nanometer-scale organization of the distinct outer and inner mitochondrial membranes, cristae, or neighboring organelles^3,6,36^. Conversely, *in vitro* structural studies have resolved DRP1 assemblies in molecular detail, but in the absence of native membrane and contact-site physiology^27–29^. Cellular cryo-electron tomography (cryo-ET) bridges this divide by enabling visualization of cellular architecture in a native state, at nanometer-scale resolution. Previous cryo-ET analysis of pharmacologically induced mitochondrial fragmentation provided a detailed landscape of constriction sites^37^, but without key molecular markers, it could not unambiguously link constriction to DRP1. As a result, it remains unclear whether DRP1-associated constrictions share a common ultrastructure or whether their architecture differs depending on the molecular state of DRP1 assemblies engaging the membrane.

Here, by combining cryo-correlative light and electron microscopy (cryo-CLEM) with cryo-ET, we visualize DRP1-associated mitochondrial constriction intermediates *in situ*. We show that DRP1 associates with a range of mitochondrial constrictions, and DRP1-positive sites show a crowded, organized cellular microenvironment characterized by persistent ER contacts and association with cytoskeletal filaments. Using quantitative *surface morphometrics*, we show that distinct ultrastructural signatures are associated with DRP1-positive mitochondria. Mitochondrial sites enriched in both DRP1 and MFF show enhanced interactions with the surrounding cellular environment, particularly increased ER contact surface area. In contrast, expression of the GTP hydrolysis-deficient DRP1 variant, DRP1-K38A^19,31,33,38^, reveals a distinct ultrastructural state characterized by increased ER-mitochondria contact distance and pronounced cristae remodeling. Taken together, our work reveals multiple ultrastructural states of DRP1-associated mitochondrial constriction characterized by differences in mitochondrial membrane remodeling and ER interactions.

## Results

### Cryo-correlative light and electron tomography captures mitochondrial constrictions across DRP1 assembly and activity states

DRP1 accumulates as discrete foci on mitochondria prior to fission, a behavior well documented by time-lapse fluorescence microscopy in several studies^3,6,35,39^. We reasoned that targeting these foci with fluorescence-guided cryo-ET would allow us to visualize DRP1-associated mitochondrial constrictions and capture ultrastructural intermediates that may precede membrane scission. To achieve this, we employed three strategies to target DRP1-associated mitochondrial membranes.

First, we expressed DRP1 as an N-terminal SNAP tag fusion (SNAP-DRP1) in HeLa cells and labeled mitochondria with MitoTracker™ Green. We then used SNAP-DRP1 and MitoTracker fluorescence colocalization to guide cryo-ET data collection, hereafter referred to as the ‘DRP1-only’ dataset (**Fig. 1A; Extended Data Fig. 1A, B; Supplementary Movie 1**). Second, to examine mitochondrial constrictions enriched in DRP1 and its mitochondrial receptor, we co-expressed SNAP-DRP1 with an N-terminal GFP fusion of MFF (GFP-MFF) in HeLa cells. MFF is a major outer mitochondrial membrane receptor for DRP1 and promotes its recruitment, oligomerization, and activation^23,25,40^. We subsequently used the colocalized SNAP-DRP1 and GFP-MFF fluorescence to guide cryo-ET tilt series acquisition of SNAP-DRP1- and GFP-MFF-enriched mitochondrial membranes, hereafter referred to as the ‘DRP1-MFF’ dataset **(Fig. 1B; Extended Data Fig. 1A, C; Supplementary Movie 2)**. In parallel, we acquired tilt series of mitochondria from the same sample that lacked detectable DRP1 and MFF fluorescence. This dataset served as an internal control and is hereafter referred to as the ‘DRP1-MFF negative (-ve)’ dataset (**Fig. 1C; Extended Data Fig. 1A, D)**. Finally, to examine mitochondrial constrictions associated with GTP-bound DRP1 assemblies, we expressed DRP1-K38A, fused N-terminally to mNeonGreen (mNeonGreen-DRP1-K38A), in mouse embryonic fibroblast (MEF) cells. DRP1-K38A is a well-characterized, oligomerization-competent mutant that binds GTP but cannot hydrolyze it and acts as a dominant-negative mutant that inhibits mitochondrial fission ^19,31,33,38^. For this dataset, we performed cryo-fluorescence microscopy after tilt-series acquisition to determine *post hoc* whether the observed tomograms represent DRP1-positive sites or not. We classified these tomograms as the ‘DRP1-K38A’ and the ‘DRP1-K38A negative (-ve)’ datasets, respectively **(Fig. 1D, E; Extended Data Fig. 1A, E, F; Supplementary Movie 3).**

**Fig. 1:**
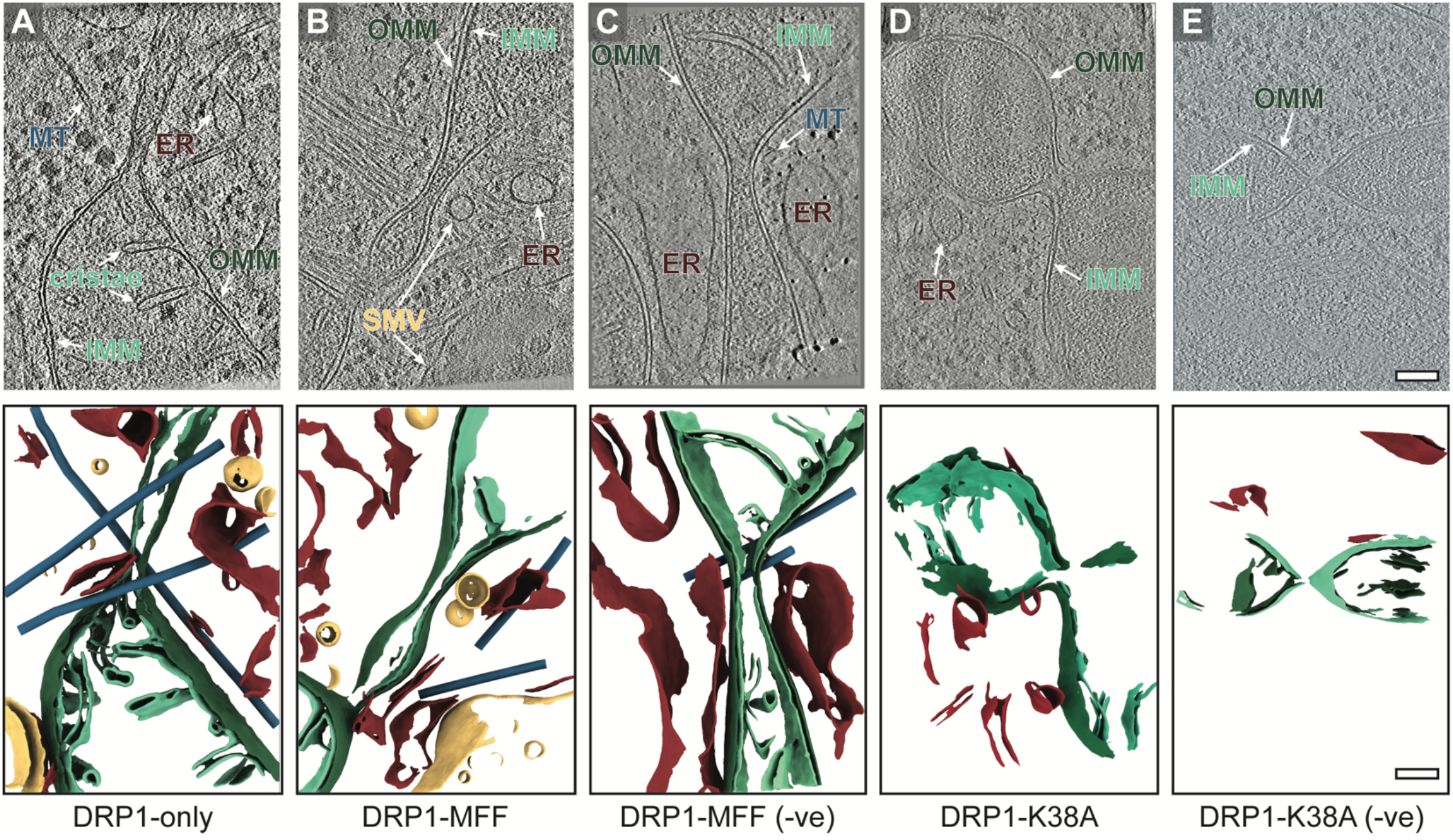
Cryo-correlative light and electron tomography reveals mitochondrial constrictions across DRP1 assembly and activity states. (A-E) Representative tomogram z-slice (top) and corresponding 3D segmentation (bottom) of constricted mitochondrial region for DRP1-only (A), DRP1-MFF (B), DRP1-MFF negative (-ve) (C), DRP1-K38A (D), and DRP1-K38A negative (-ve) (E) datasets. The cellular components are colored as follows in the segmentation: Inner mitochondrial membrane (IMM, light green); outer mitochondrial membrane (OMM, dark green); Endoplasmic reticulum (ER, red); single-membrane vesicles (SMV, yellow); and microtubules (MT, blue). The segmented features are marked in the tomogram slice with white arrows and labels. Scale bar: 100 nm.

Together, these targeting strategies allowed us to sample mitochondrial ultrastructure across a spectrum of DRP1-enriched mitochondrial membranes. Across all experimental groups [DRP1-only; DRP1-MFF; DRP1-MFF (-ve); DRP1-K38A; and DRP1-K38A (-ve)], tomograms showed mitochondria associated with various subcellular features, including the ER, single-membrane vesicles (SMVs), as well as cytoskeletal filaments **(Fig. 1A-E; Extended Data Fig. 2 and 3**). Interestingly, despite using multiple strategies to target DRP1-enriched mitochondrial membranes, we never observed any discernible DRP1 filaments, lattices, or ring-like assemblies, even at highly constricted mitochondrial regions across datasets, as reported in previous *in vitro* studies^27–29^.

### DRP1-positive mitochondria exhibit varying degrees of constriction

Visual inspection of the tomograms revealed substantial variation in the extent of mitochondrial constriction, both within and across our experimental conditions **(Extended Data Fig. 2 and 3)**. To quantitatively assess this variation, we segmented the outer mitochondrial membranes and analyzed the resulting surfaces using the *Surface Morphometrics*^41,42^ pipeline. To measure membrane constriction, we used OMM curvedness and OMM intercomponent distance as paired geometric descriptors **(Fig. 2A-C; Extended Data Fig. 4A and B)**. OMM curvedness captures local membrane curvature; values were converted into diameters of curvature and then averaged to estimate the overall mitochondrial constriction diameter (see details in *Materials and Methods*). OMM intercomponent distance reflects the per-triangle distance between opposing OMM faces at the constriction sites, providing a complementary readout of membrane apposition.

**Fig. 2:**
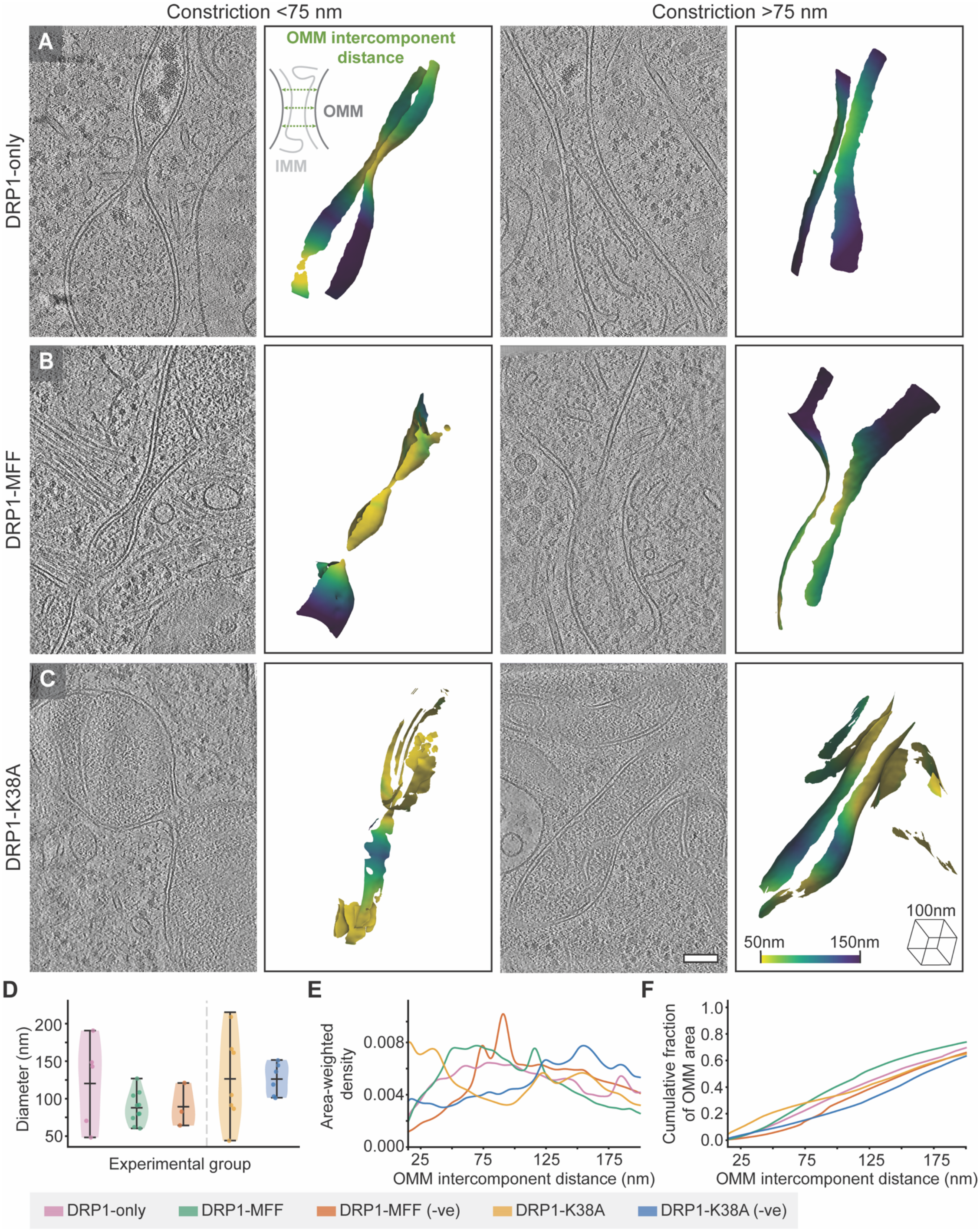
DRP1-positive mitochondria exhibit varying degrees of constriction. (A-C) Representative z-slice through the tomogram and corresponding OMM surface, overlaid with OMM intercomponent distance measurements for highly constricted (constriction <75 nm; left) and least constricted (constriction >75 nm; right) mitochondria in the DRP1-only (A), DRP1-MFF (B), and DRP1-K38A (C) datasets. **(D)** A violin plot of constriction diameter estimated by the average diameter of curvature, measured at defined constricted sites based on OMM intercomponent distance of ≤50 nm across all datasets: DRP1-only (pink), DRP1-MFF (green), DRP1-MFF (-ve) (orange), DRP1-K38A (yellow), and DRP1-K38A (-ve) (blue). Each point represents a measurement from an individual mitochondrion; horizontal bars indicate the median and interquartile range. The dashed gray vertical line separates the wild-type DRP1-SNAP datasets (left) from the DRP1-K38A catalytic mutant datasets (right), which were acquired from different cell lines. **(E)** Kernel density estimation (KDE) plot of the area-weighted density of OMM intercomponent distances (proxy for constriction diameter) for all datasets. The plot shows a distinct peak at shorter OMM intercomponent distances for the DRP1-K38A dataset (yellow). **(F)** Empirical Cumulative Distribution Function (ECDF) plot of OMM intercomponent distance for all datasets, showing an enriched fraction of the tightest OMM intercomponent distances for the DRP1-K38A dataset.

The estimated mitochondrial constriction diameters varied across all datasets **(Fig. 2D)**. The DRP1-only dataset spanned approximately 50-200 nm, while the DRP1-MFF dataset showed a narrower range of approximately 60-125 nm. Similar to the DRP1-only dataset, the DRP1-K38A dataset showed a broad distribution, with diameters spanning approximately 50-220 nm. This range is notably broader than that observed for mitochondria without fluorescence correlation (i.e., the DRP1-MFF (-ve) and DRP1-K38A (-ve) datasets; all available data used) **(Fig. 2D).** This heterogeneity is consistent with live-cell studies showing that mitochondrial DRP1 puncta encompass both fission-productive and non-productive assemblies^6,32^.

We next compared the frequency distributions of OMM intercomponent distances to determine how often different constriction states occurred in each experimental group (**Fig. 2E, F**). The DRP1-only dataset showed a broad distribution without a prominent peak (**Fig. 2E**). The DRP1-MFF dataset also showed a broad distribution, however, with a peak at approximately 50-75 nm, indicating an enrichment of intermediate constrictions relative to the DRP1-only group. The DRP1-K38A dataset showed the highest frequency of short OMM intercomponent distances of approximately 20-40 nm, indicating an increased prevalence of deeply constricted mitochondria. Additionally, this group also showed a small secondary peak at approximately 135-160 nm, suggesting DRP1-K38A-associated mitochondria may be trapped in two distinct constriction states: one very constricted and one less so. In contrast, the DRP1-K38A (-ve) dataset showed a broad distribution that peaked at larger distances of approximately 150 nm. This suggests that the higher occurrence of more constricted mitochondria in the DRP1-K38A dataset may reflect local DRP1-K38A assembly rather than a cell-wide effect of dominant-negative expression.

Together, these measurements show that DRP1-positive mitochondria span a broad range of constriction states, from minimally constricted to deeply constricted. Importantly, the relative abundance of these states differs across the DRP1 assembly and activity contexts examined here.

### Inter-membrane spacing at constriction sites varies with DRP1 assembly and activity states

Previous cryo-ET work demonstrated the coordination of the OMM and the inner mitochondrial membrane (IMM) constriction, with the OMM-IMM distance decreasing from approximately 14 nm in less constricted regions to approximately 10 nm at constrictions narrower than 150 nm^37^. Those measurements were made manually by placing points on either side of the intermembrane space in 2D tomogram slices, consistent with state-of-the-art methods used in cryo-ET studies at the time^43,44^. Although informative, this approach limits the precision, accuracy, and sampling density needed to resolve finer differences in intermembrane distance relevant to protein-membrane or protein-lipid interactions. Moreover, these measurements were performed without correlative DRP1 labeling, precluding the identification of DRP1-associated constriction sites ^37^. To address both limitations, we used surface-based quantifications to measure OMM-IMM distances across our experimental groups (**Fig. 3; Extended Data Fig. 4A**).

**Fig. 3:**
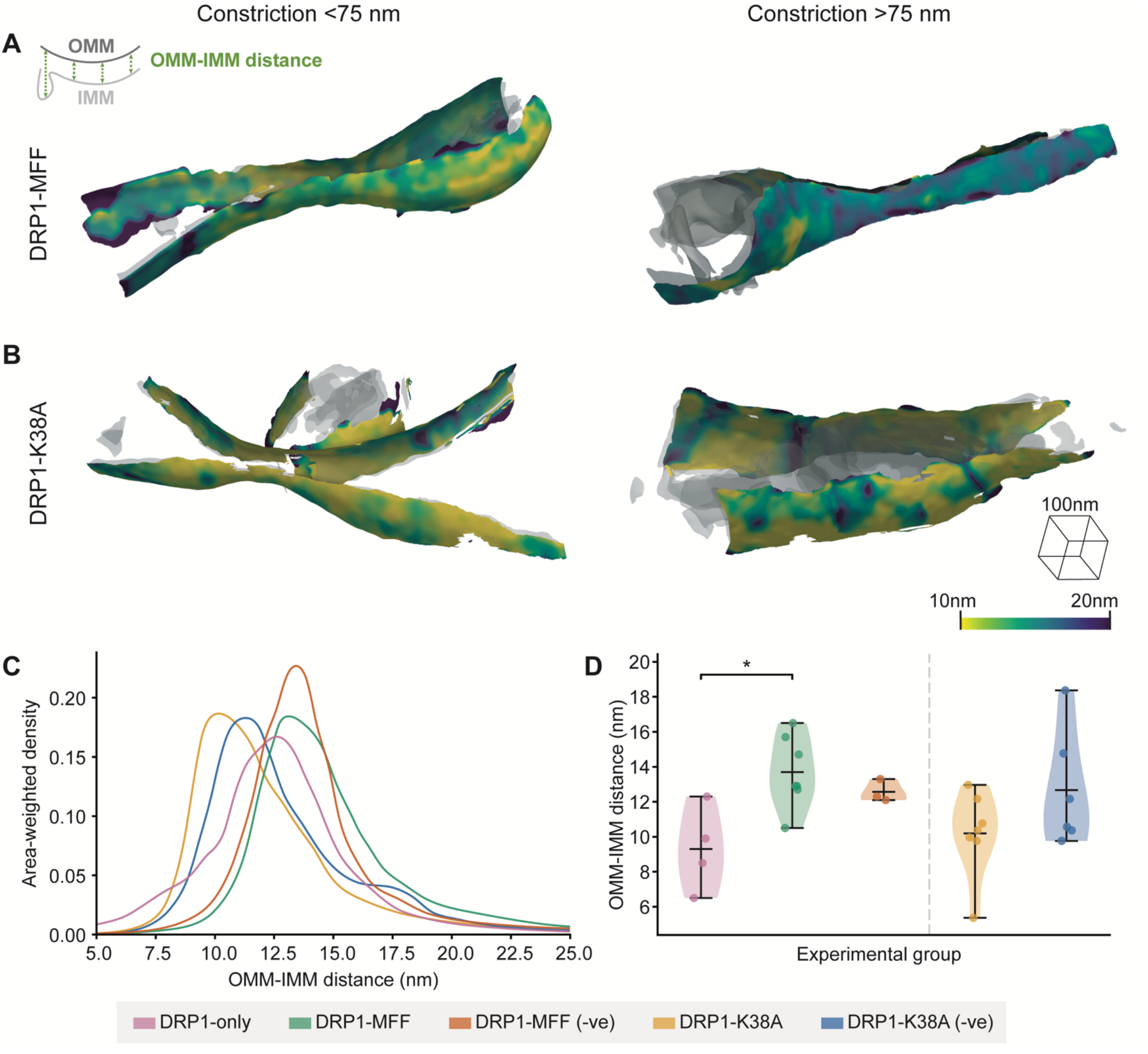
Inter-membrane spacing at constriction sites differs between GTP-hydrolysis-competent and stalled DRP1 states. (A, **B)** OMM surfaces overlaid with OMM-IMM intermembrane distance measurements for highly constricted (constriction <75 nm) (left) and least constricted (constriction>75 nm) (right) mitochondria for the DRP1-MFF (A) and DRP1-K38A (B) datasets. **(C)** KDE plot of the area-weighted density distribution of OMM-IMM distances for all datasets: DRP1-only (pink), DRP1-MFF (green), DRP1-MFF (-ve) (orange), DRP1-K38A (yellow), and DRP1-K38A (-ve) (blue). The DRP1-K38A dataset shows a shift toward lower OMM-IMM distances compared with the DRP1-K38A (-ve) dataset. **(D)** Violin plots of OMM-IMM distance measured at defined constricted sites, based on OMM intercomponent distance of ≤50 nm, across all datasets. The DRP1-MFF dataset shows significantly higher OMM-IMM distances compared to the DRP1-only dataset. Each data point represents a measurement from an individual mitochondrion; horizontal bars indicate the median and interquartile range. Statistical significance was determined by a Mann-Whitney U test (*: p<0.05).

We first measured OMM-IMM spacing across the entire mitochondrial surface **(Fig. 3C)**. The DRP1-only, DRP1-MFF, and DRP1-MFF (-ve) datasets showed comparable distributions centered at approximately 12.5-13.5 nm **(Fig. 3A, C)**. These values are comparable to those previously reported for less-constricted mitochondrial regions^37^. This is not surprising, considering the area of the non-constricted mitochondrial region is much higher compared to that of the constricted part. Likewise, the DRP1-K38A and DRP1-K38A (-ve) datasets largely overlapped but peaked at shorter distances of approximately 10-11.5 nm **(Fig. 3B, C)**.

We next asked whether OMM-IMM spacing differed specifically at deeper constrictions. To address this, we restricted the analysis to regions with OMM constriction widths below 50 nm **(Fig. 3D)**. In this subset, the DRP1-only dataset showed an average OMM-IMM distance of approximately 9 nm. This is significantly lower compared to the DRP1-MFF dataset, which showed OMM-IMM distances averaging close to 14 nm. This divergence may reflect differences in constriction stage, DRP1 receptor-mediated membrane remodeling, or the distinct molecular composition of MFF-recruited assemblies. The OMM-IMM distances for the DRP1-MFF (-ve) dataset remained similar to those for the DRP1-MFF dataset, averaging close to 12.5 nm, similar to the global OMM-IMM spacing **(Fig. 3D)**. The DRP1-K38A dataset did show a trend toward shorter OMM-IMM spacing compared to the DRP1-K38A (-ve) dataset, consistent with our initial analysis, averaging approximately 10 nm and 12.5 nm, respectively. However, this difference was not statistically significant **(Fig. 3D).** Together these measurements demonstrate that deep mitochondrial constriction is not necessarily accompanied by close opposition of the OMM and IMM. While relatively wide intermembrane spacing was maintained at DRP1-MFF and DRP1-K38A colocalized constrictions, close membrane opposition was observed in the DRP1-only datasets. These data suggest that membrane apposition at constriction sites is not simply a geometric consequence of OMM narrowing but is also associated with the molecular context of DRP1 assembly and activity.

### ER-mitochondria contact geometry differs across DRP1 assembly and activity states

ER-mitochondria contacts play an important role in mitochondrial fission, where ER tubules associate with the OMM and contribute to local membrane remodeling and constriction^3^. However, how ER-mitochondria contact morphology varies with DRP1 molecular state remains unclear. Having established that DRP1-positive mitochondrial constrictions display distinct membrane ultrastructural signatures, we next asked whether ER-mitochondria contact properties differ across DRP1 activity and assembly states. ER membranes were consistently observed in proximity to the OMM at nearly all mitochondrial constriction sites captured by cryo-ET **(Fig. 1**; **Fig. 4A-C; Extended Data Fig. 5A and B)**. Importantly, we observed ER association across constriction diameters ranging from broad to highly narrowed, suggesting that ER contacts are maintained throughout fission.

**Fig. 4:**
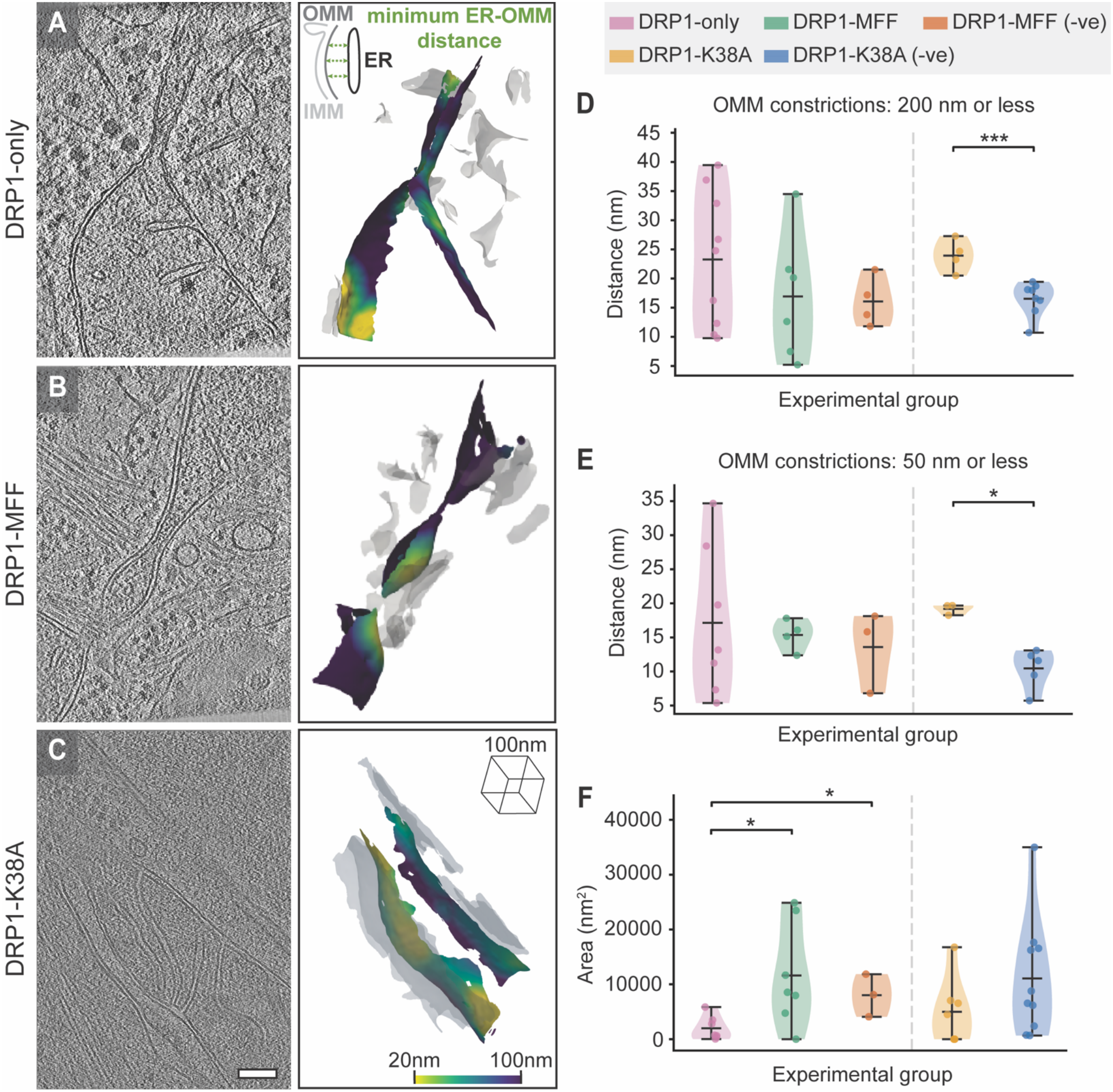
ER-mitochondria contact geometry differs across DRP1 assembly and activity states. (A-C) Representative z-slice through tomogram (left) and the OMM surface overlaid with ER-mitochondria distance measurements and ER membrane (gray) surfaces (right) for DRP1-only (A), DRP1-MFF (B), and DRP1-K38A (C) datasets. A cartoon illustrating the quantification of minimum OMM-ER distance is shown at the top left in (A). The color scale at the bottom right in (C) indicates the minimum OMM-ER distance. **(D, E)** Violin plots of ER-mitochondria contact distances measured at defined regions with OMM intercomponent distance either being ≤200 nm (D) or ≤50 nm (E) across all datasets: DRP1-only (pink), DRP1-MFF (green), DRP1-MFF (-ve) (orange), DRP1-K38A (yellow), and DRP1-K38A (-ve) (blue). In both (D) and (E), the DRP1-K38A dataset shows significantly higher OMM-ER distances than the DRP1-K38A (-ve) dataset. **(F)** Violin plot of ER-mitochondria contact surface area in regions defined as having an ER-OMM contact distance of ≤200 nm for all datasets. The DRP1-MFF dataset shows significantly higher ER-mitochondria contact surface area compared to the DRP1-only dataset. For all plots, each data point represents a measurement from an individual mitochondrion; horizontal bars indicate the median and interquartile range. Statistical significance was determined by a Mann-Whitney U test (*: p<0.05, ***: p<0.005).

To determine how ER proximity to constricted mitochondrial membranes varies across DRP1 assembly states, we quantified minimum ER-OMM distances across all datasets **(Fig. 4A-C; Extended Data Fig.4A; Extended Data Fig. 5A and B)**. We measured these distances in regions with OMM intercomponent distances of 200 nm or less **(Fig. 4D)** to analyze a broad population of mitochondrial constrictions, and 50 nm or less **(Fig. 4E)** to target highly constricted mitochondrial regions. At mitochondrial constrictions of 200 nm or less, the DRP1-only and the DRP1-MFF datasets showed a similar broad distribution of ER-OMM distances, with medians of approximately 24 nm and 17 nm, respectively **(Fig. 4D)**. The DRP1-MFF (-ve) dataset, however, showed a relatively narrow distribution with a median distance of approximately 16 nm. Overall, these three datasets showed no significant differences. The DRP1-K38A dataset exhibited a narrow distribution with a median distance of approximately 24 nm, significantly higher than that of the DRP1-K38A (-ve) dataset (approximately 16 nm) **(Fig. 4D)**.

The same overall pattern was evident at deep constrictions (50 nm or less) **(Fig. 4E)**. The DRP1-only dataset showed the broadest distribution of ER-OMM distances, with a median of approximately 17 nm **(Fig. 4E)**. On the contrary, the DRP1-MFF dataset showed a relatively narrow distribution, with a median distance of approximately 15 nm **(Fig. 4E)**. In comparison, the DRP1-MFF (-ve) dataset showed a relatively broad distribution, with a median distance of approximately 14 nm. In the DRP1-K38A dataset, ER-OMM distances were more tightly distributed, with a median of approximately 19 nm, again significantly greater than that observed in the DRP1-K38A (-ve) dataset **(Fig. 4E)**. The consistent tight distribution of ER-OMM distances for the DRP1-K38A dataset across constriction diameters is suggestive of uniform ER proximity in this dataset. Overall, these measurements indicate that ER-OMM proximity varies across DRP1 assembly states, with the widest ER-mitochondrial distances associated with DRP1-K38A assemblies.

While minimum ER-OMM distance captures membrane proximity, it does not reflect the extent of ER association along the mitochondrial surface. We therefore quantified the ER-mitochondria contact area across all datasets to determine whether the extent of this association varied across DRP1 assembly and activity states **(Fig. 4F)**. For this analysis, we defined contact as an ER-OMM distance of 30 nm or less, as previously reported^41^. We measured contact area at mitochondrial regions with OMM intercomponent distances of 200 nm or less to sample a broad population of constrictions. The DRP1-only dataset showed a significantly smaller contact area and a narrower distribution than both the DRP1-MFF and DRP1-MFF (-ve) datasets. Together with the broad distribution of ER-OMM distances, this smaller contact area may indicate that mitochondria from the DRP1-only dataset form short, transient contacts with ER. The DRP1-MFF dataset showed the largest median contact area across all datasets. Taken together with the narrow distribution of ER-OMM distances at highly constricted regions, this could therefore suggest more stable and longer ER-mitochondria contacts at DRP1-MFF-enriched sites.

The DRP1-K38A dataset showed a narrower distribution of contact areas than the DRP1-K38A (-ve) dataset, but the median contact area was similar between the two groups. Thus, although minimum ER-OMM distances were increased in the DRP1-K38A dataset, the total contact area did not change significantly. One possible explanation is that much of the increased distance remained within the 30 nm threshold used to define contact. Together, these measurements indicate that ER membranes remain associated with mitochondrial constrictions across the datasets, while the proximity and extent of contact vary with DRP1 assembly and activity context.

### Cristae ultrastructure is remodeled in a DRP1 activity-dependent manner

DRP1 and its mitochondrial receptors have previously been implicated in cristae remodeling during intrinsic apoptosis ^45^. Loss of DRP1 or its receptors MiD49 and MiD51 impairs cristae remodeling, whereas MFF knockout has little to no effect, suggesting that receptor context can influence the relationship between DRP1-mediated fission and cristae remodeling^45^. This further raises the question of whether different DRP1 functional states influence cristae ultrastructure differently. We therefore examined intra-cristae distance and IMM curvedness as complementary measures of cristae ultrastructure across our cryo-ET datasets.

We first measured the intra-cristae distance, the separation between the opposing membranes of an individual crista **(Extended Data Fig. 4A; Fig. 5A-C; Extended Data Fig. 6A and B)**. The DRP1-only and DRP1-MFF datasets showed similar distributions for intra-cristae distances, with peaks at approximately 19-21 nm **(Fig. 5D)**. These values were slightly lower than those observed in the DRP1-MFF (-ve) dataset, which showed a peak at approximately 22 nm. Thus, DRP1-MFF enrichment did not substantially shift intra-cristae spacing relative to the corresponding fluorescence-negative population. This observation agrees well with MFF’s minimal role in cristae remodeling^45^. The DRP1-K38A dataset showed a distinct intra-cristae distance peak at approximately 12 nm, the lowest across all datasets **(Fig. 5D)**. By contrast, the DRP1-K38A (-ve) dataset showed a broad intra-cristae distance distribution, with a peak around 17 nm. The shift toward smaller intra-cristae distances in the DRP1-K38A mitochondrial dataset suggests more tightly apposed cristae membranes.

**Fig. 5:**
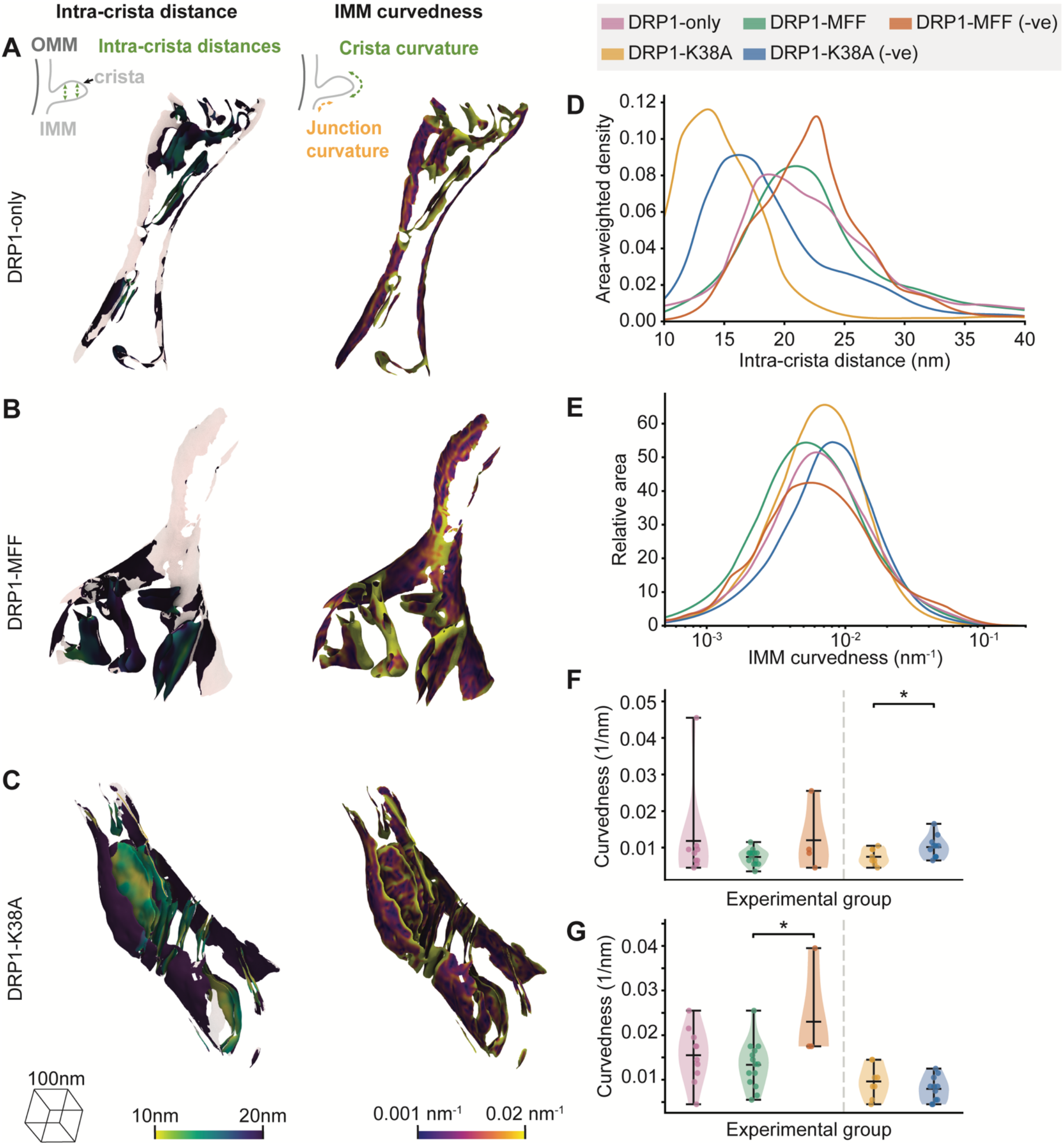
Cristae ultrastructure is remodeled in a DRP1 activity-dependent manner. (A-C) Representative IMM surfaces overlaid with measured intra-crista distances (the distance from one side of the crista to the other) (left) and IMM curvedness (right) for DRP1-only (A), DRP1-MFF (B), and DRP1-K38A (C) datasets. A simplistic cartoon illustrating the intra-crista distance and IMM curvature quantification is shown at the top in (A). The colored scales at the bottom in (C) indicate intra-crista distance (left) and IMM curvedness (right). **(D)** KDE plot of intra-crista distance distributions across all datasets. The distribution reveals a distinct peak at shorter intra-crista distances for the DRP1-K38A dataset (yellow). **(E)** Histogram of IMM curvedness for all datasets. **(F)** Violin plot of cristae membrane curvature for all datasets. The DRP1-K38A dataset shows a significant reduction in cristae membrane curvature (increase in cristae ordering) relative to the negative dataset. **(G)** Violin plot of cristae junction curvedness for all the datasets. The plot shows a significant reduction in junction curvedness in the DRP1-MFF dataset relative to the DRP1-MFF (-ve) dataset. For all the violin plots, each data point represents a measurement from an individual mitochondrion; horizontal bars indicate the median and interquartile range. Statistical significance was determined by a Mann-Whitney U test (*: p<0.05).

We next assessed IMM curvature to determine whether these differences in intra-cristae spacing were accompanied by broader changes in membrane geometry (**Fig. 5E**). Both the DRP1-only and DRP1-MFF datasets showed IMM-curvature distributions similar to the DRP1-MFF (-ve) dataset. Similarly, the IMM-curvature distributions for the DRP1-K38A and DRP1-K38A (-ve) datasets were comparable (**Fig. 5E**). Thus, global IMM curvedness did not show significant differences among conditions. Because this global measurement could obscure local changes, we analyzed the cristae membrane **(Fig. 5F)** and cristae junction **(Fig. 5G)** separately. We observed that cristae curvature did not change significantly across the DRP1-only, DRP1-MFF, and DRP1-MFF (-ve) datasets. However, the DRP1-K38A dataset showed a significant reduction in cristae curvedness compared to the DRP1-K38A (-ve) dataset **(Fig. 5F)**. In contrast, the DRP1-only and DRP1-MFF datasets showed differences in local junction curvedness compared to the DRP1-MFF (-ve) dataset **(Fig. 5G)**. Junction curvature decreased significantly in the DRP1-MFF dataset compared to the DRP1-MFF (-ve) dataset. In contrast, junction curvature remained comparable between the DRP1-K38A and DRP1-K38A (-ve) datasets.

Together, these measurements reveal distinct, region-specific changes in cristae architecture across DRP1 experimental contexts. DRP1-K38A enrichment is associated with tighter cristae membrane apposition and reduced cristae body curvature, whereas DRP1-MFF enrichment is associated with reduced curvature at cristae junctions.

## Discussion

The canonical model of mitochondrial fission, informed largely by structures resolved *in vitro*, proposes that DRP1 forms oligomeric rings or lattice assemblies that mechanically constrict and sever the mitochondria^27–29^. While foundational for defining DRP1 assembly, these structures necessarily strip away native membrane topology and cellular context. Here, we image DRP1-positive mitochondrial constrictions *in situ* at nanometer-scale resolution across distinct DRP1 assembly and activity states. Our findings reveal substantial heterogeneity in the ultrastructure of DRP1-positive mitochondria, extending beyond OMM constriction to encompass differences in OMM-IMM spacing, ER-mitochondria interactions, and cristae architecture. Notably, despite targeting DRP1-enriched mitochondrial regions, we never observed DRP1 oligomeric assemblies frequently observed in *in vitro* reconstitution studies^27–29^. Together, our study provides an ultrastructural perspective of mitochondrial fission in which DRP1-associated constrictions encompass multiple membrane-remodeling states within their native cellular environment.

A notable feature of our datasets was the broad range of mitochondrial constriction diameters, which differed between associated DRP1 states (**Fig. 2**). Mitochondria identified by DRP1 signal alone exhibited a broad distribution of constriction diameters. This is consistent with previous studies that have distinguished stable, non-productive DRP1 puncta from productive puncta that undergo further contraction before fission; non-productive puncta can nevertheless generate substantial mitochondrial constriction^6^. Thus, the wide distribution of constriction diameters in our DRP1-only dataset may reflect a mixture of DRP1 assemblies at different stages of maturation, including those that have accumulated in preconstricted regions but have not progressed to a fission-competent state. In contrast, mitochondria detected by DRP1-MFF colocalization showed a relatively narrow range enriched for intermediate constrictions (50-75 nm). This enrichment of lower constrictions compared to the DRP1-only state might suggest that these sites likely mark MFF-engaged DRP1 assemblies that are more stably engaged with the OMM and maturing toward a productive state. This agrees well with previous studies showing MFF accumulation at mitochondrial constriction sites and that its enrichment at these sites correlates with active DRP1-mediated division^3,6,48^. This is particularly relevant in light of recent work by Zollo *et al.* showing that DRP1 oligomers diffuse along the mitochondrial surface, stall at preconstricted sites, and subsequently accumulate before fission^35^. Their observation that MID49/51 promotes DRP1 motility, whereas MFF does not promote the same scanning behavior, indicates a possible role of MFF in DRP1 accumulation at fission sites. Our cryo-ET data provide a complementary ultrastructural perspective, with the broad diameter distribution of DRP1-associated mitochondria being compatible with a mixture of mobile and stalled assemblies, whereas MFF-enriched structures are consistent with a more receptor-engaged, preconstricted state.

The DRP1-K38A dataset provided a further perspective on the relationship between DRP1 catalytic activity and mitochondrial constriction. Although this dataset showed a broad range of constriction diameters, it was enriched for a population of highly constricted mitochondrial morphologies (**Fig. 2**). The DRP1-K38A mutant can oligomerize, associate with the OMM, and retain the ability to bind GTP^31,38,49^. However, it is defective in GTP hydrolysis and nucleotide release and therefore fails to sever the mitochondria^31,38,50^. Hence, the enrichment of narrow constrictions under DRP1-K38A expression conditions is counterintuitive. One plausible explanation for this enrichment is the capture of stalled fission intermediates that cannot undergo scission due to DRP1-K38A interactions. This aligns with a recent study using platinum replica EM, which showed tight constrictions in mitochondria under DRP1-K38A overexpression conditions^51^. Therefore, the highly constricted mitochondria in our DRP1-K38A dataset might reflect a late-stage constricted morphology trapped just before fission. This dataset also revealed a secondary peak at lower constriction distances, which might suggest an assembly trapped in the early recruitment phase. However, our study also revealed substantial variability in constriction levels even in DRP1-K38A-positive mitochondria, suggesting multiple ultrastructural states exist upon expression of this GTP hydrolysis-incompetent mutant. Together, these findings support a model in which DRP1-associated mitochondrial constrictions comprise multiple ultrastructural states rather than a single obligate intermediate, and in which DRP1 assembly and its nucleotide state influence the probability of progressing toward deeper constriction.

In addition to OMM constriction, we observed differences in OMM and IMM organization at deeply constricted mitochondrial regions. Analysis of OMM-IMM spacing at highly constricted OMM sites showed significant remodeling of mitochondrial membranes under DRP1-only expression conditions. The OMM-IMM spacing decreased significantly in the DRP1-only dataset at deep constrictions. The OMM-IMM spacing in both the DRP1-MFF and DRP1-K38A datasets remained unchanged compared with their respective controls (**Fig. 3C)**. This could indicate that the remodeling events that decrease OMM-IMM spacing under our experimental conditions are GTP hydrolysis-dependent. Additionally, the absence of these narrow distances in the DRP1-MFF co-expression conditions could indicate that MFF enrichment may perturb DRP1 GTP hydrolysis-dependent membrane remodeling at these sites. The reduction in OMM-IMM spacing may therefore represent a remodeling event rather than an inevitable geometric consequence of OMM constriction, which is associated with highly constricted mitochondrial morphology that most often precedes fission events.

ER-mitochondria contacts are crucial for mitochondrial fission, and consistent with this, we observe ER membranes in proximity to mitochondria across all our datasets. Our analysis shows that ER-mitochondria contacts occur across a wide range of constriction diameters. This finding reinforces the view that ER contacts are a pervasive feature of mitochondrial division sites rather than a transient feature associated with a particular stage. However, our analysis further indicates that ER proximity to mitochondria and the extent of close apposition between them vary with DRP1 activity and assembly state. Across our datasets, the median minimum ER-OMM distances at constrictions vary between approximately 10 and 25 nm **(Fig. 4D, E)**, which aligns well with the majority of ER-mitochondrial contact distances previously reported in mouse liver hepatocytes^52^. The minimum ER-OMM distance analysis may therefore provide insights into ER-mitochondria contact distances. Specifically, the DRP1-only dataset revealed variable ER-mitochondria distances and significantly smaller contact areas. This could indicate that ER-mitochondria contacts at DRP1-only enriched sites are more transient or dynamic and therefore have a smaller contact area (**Fig. 4D-F**). For the DRP1-MFF dataset, the minimum ER-mitochondria distance distribution becomes more uniform at narrow constrictions, and the ER-mitochondria contact area is significantly higher. This could suggest longer and more uniform contacts at DRP1-MFF-enriched sites, particularly at deeper constrictions (**Fig. 4D-F**). This aligns well with an earlier study showing higher MFF engagement at mid-zone mitochondrial fission sites, which are consistently contacted by the ER before fission^30^. This also suggests that the DRP1-MFF dataset may be more populated with mid-zone mitochondrial constrictions. If true, this enrichment of mid-zone constriction sites may result from either increased targeting of these sites through DRP-MFF colocalized signals, or increased frequency of mid-zone fission events in DRP1-MFF coexpressed conditions, or both. However, we cannot confidently classify the constrictions in our datasets as mid-zone or peripheral because of the limited field of view. Therefore, we cannot corroborate this in our current dataset.

The DRP1-K38A dataset showed significantly higher minimum ER-OMM distances compared to the DRP1-K38A (-ve) dataset. These distances also span a very narrow range in the DRP1-K38A dataset, especially at narrow constrictions. Therefore, DRP1-K38A enrichment might affect the formation or maintenance of very tight ER-mitochondria contacts. This decreased ER proximity may be due to defective GTP hydrolysis, differences in DRP1-K38A assembly, and altered interactions with both ER and mitochondrial membranes and adaptor proteins. Given the importance of ER-OMM spacing for mitochondrial calcium uptake, these differences in membrane proximity may have functional consequences even without detectable changes in contact area. However, whether impaired DRP1 catalytic activity directly contributes to these differences in contact geometry remains unclear. Taken together, these findings suggest that ER-mitochondria contacts are most prominent at constrictions associated with enriched DRP1-MFF assemblies, a proxy for receptor-engaged DRP1 assemblies. Additionally, DRP1 GTPase activity may influence the extent of ER proximity to mitochondrial constrictions.

Our analysis of IMM ultrastructure shows a DRP1 assembly- and activity-dependent remodeling of cristae architecture. Although global IMM curvedness remained largely comparable across datasets, compartment-specific analysis uncovered distinct changes in cristae membrane (cristae body) and junction architecture. DRP1-MFF enrichment was associated with reduced cristae junction curvedness, suggesting that receptor-engaged DRP1 assemblies may be linked to localized remodeling at cristae junctions. In contrast, DRP1-K38A-enriched regions exhibited tighter cristae membrane apposition and decreased cristae membrane curvedness. These changes were not accompanied by a comparable reduction in junction curvedness. Therefore, differences between DRP1-MFF- and DRP1-K38A-associated regions suggest that IMM remodeling is differentially coupled to DRP1 recruitment and catalytic activity. Together, these findings suggest that DRP1-associated mitochondrial constrictions exhibit compartment-specific changes in cristae architecture that vary with DRP1 molecular state. However, whether these architectural differences arise from altered regulation of crista-shaping proteins or represent indirect consequences of altered mitochondrial dynamics remains unclear.

Beyond ER contacts, we consistently observed other subcellular features near mitochondrial constriction sites across all conditions **(Extended Data Figs. 2 and 3)**. We detected actin filaments throughout, consistent with reported roles in DRP1 recruitment and mitochondrial fission. Similarly, we also observed filaments of approximately 10 nm in diameter, most likely septins, which, in some cases, formed bundles at a subset of constrictions (diameter = 34-177 nm; mean = 89.8 nm). This is consistent with reports that septin2, septin7, and septin9 localize to specific mitochondrial fission sites^15,16,24,37^. Microtubules were also observed near mitochondrial constrictions, consistent with their established roles in mitochondrial transport and organelle contact formation^18,53^. Nevertheless, the contribution of individual cytoskeletal components to the distinct ultrastructural signatures observed across DRP1 activity states remains to be determined. Finally, our datasets revealed single-membrane vesicles in close proximity to constricted mitochondria, consistent with previous reports implicating late endosomal/lysosomal contacts and Golgi-derived vesicles in regulating mitochondrial fission^4,5,54^. However, because we cannot confidently annotate these structures without specific markers, we omitted them from our current analyses.

Several limitations should be considered when interpreting these data. First, cryo-ET provides static snapshots, so while the distinct ultrastructural signatures we observe across DRP1 contexts suggest different temporal stages of fission, our data cannot establish the order in which these states arise or whether a given constriction would have proceeded to scission. Second, we overexpressed all DRP1 and MFF constructs, which may alter assembly behavior relative to endogenous levels, and fluorescence-negative sites may still contain endogenous DRP1 or MFF. Third, the spatial precision of correlation exceeds the dimensions of many constrictions; therefore, we assign DRP1 signal to a particular tomogram and the mitochondria within it, rather than to a specific, localized membrane feature. Fourth, the ∼150-200 nm lamella thickness samples only a portion of each constriction, so membrane geometry is measured within a partial volume. Finally, the low throughput of correlative cryo-ET limits the sample size for each group, and larger datasets will be needed to test whether features such as the bimodal constriction distribution in the DRP1-K38A dataset are robust. Future work combining endogenous tagging, additional receptors such as MiD49/51, higher-throughput correlative workflows, and membrane structure analysis will help connect these ultrastructural signatures to the structure of the DRP1-driven fission machinery.

In conclusion, our findings support a model in which mitochondrial constrictions associated with DRP1 encompass a diverse spectrum of ultrastructural states shaped by DRP1 assembly context and catalytic activity **(Fig. 6)**. Beyond outer mitochondrial membrane constriction, these states are accompanied by distinct changes in OMM-IMM spacing, ER-mitochondria contacts, and cristae architecture, highlighting the coordinated remodeling of multiple mitochondrial compartments during fission. Together, our cellular cryo-CLEM-guided cryo-ET approach provides a nanoscale view of mitochondrial fission in its native cellular environment and establishes a framework for understanding how DRP1-associated membrane remodeling integrates with the surrounding organelle and cytoskeletal landscape.

**Fig. 6:**
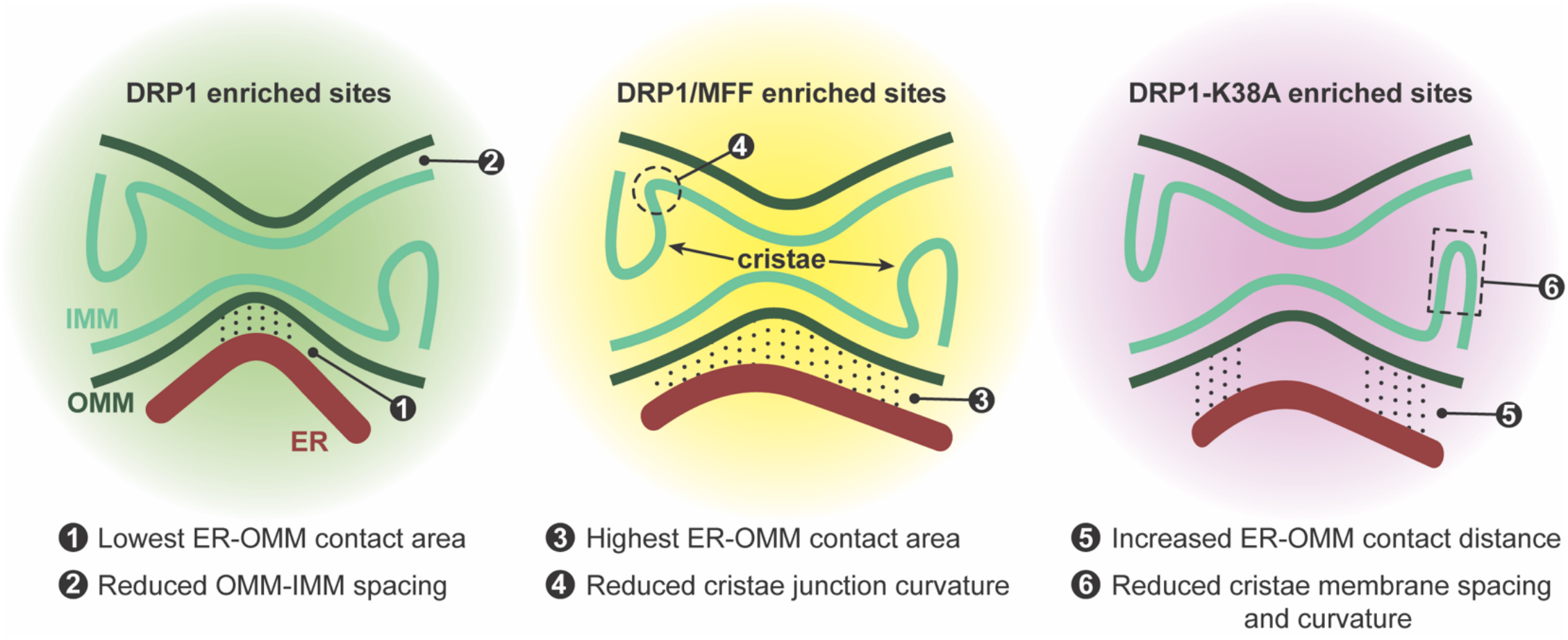
Model of DRP1 assembly- and activity-dependent ultrastructure remodeling at DRP1-enriched mitochondrial constriction sites. Schematic summary of mitochondrial ultrastructure remodeling at DRP1-enriched constriction sites in distinct assembly and activity states. Mitochondria exhibiting similar degrees of constriction display distinct ultrastructural signatures depending on DRP1 assembly state. Mitochondrial regions enriched for DRP1 alone (green) show the smallest ER-mitochondria contact area (1; black dotted pattern) and reduced OMM-IMM spacing (2) at deep constrictions. In comparison, mitochondrial regions co-enriched for DRP1 and MFF (yellow) show significantly higher ER-mitochondria contact area (3) and reduced curvature of cristae junctions (4; dashed circle). Mitochondrial regions enriched for the GTPase-deficient mutant DRP1-K38A (pink) show increased minimum ER-OMM distance (5) and significantly reduced cristae membrane spacing and curvature (narrow cristae) (6; dashed rectangle).

## Acknowledgements

We thank members of the Mosalaganti, Grotjahn, and Barad laboratories for discussion. We thank the University of Michigan cryo-electron microscopy (U-M cryo-EM) facility for its technical and computational support. We also thank Will Lessin for managing the cryo-electron microscopy facilities at Scripps Research, and JC Ducom and Lisa Dong for managing the high-performance computing cluster for the data collection and analysis presented in this manuscript.

## Author contributions

S.M., D.A.G., and B.A.B. conceived the project. P.V.J. and B.A.B. designed experiments. P.V.J., K.E., T.B., H.R., and B.A.B. performed cryo-ET sample preparation and data collection. N.D. provided validation of constructs. P.V.J., K.E., T.B., and B.A.B. processed cryo-ET data. B.A.B. and M.A.F. performed surface morphometric analysis. P.V.J., S.M., and D.A.G. wrote the original draft. All authors reviewed and provided revisions.

## Materials and Methods

### Plasmids

The SNAP-DRP1 plasmid (Addgene plasmid # 141159; http://n2t.net/addgene:141159; RRID: Addgene_141159) and the GFP-MFF plasmid (Addgene plasmid # 49153; http://n2t.net/addgene:49153; RRID: Addgene_49153) were a gift from Gia Voeltz. The mNeonGreen-DRP1-K38A was synthesized by Twist Biosciences (sequence in supplement).

### Mammalian cell culture

All cells were maintained in a humidified atmosphere containing 5% CO₂ at 37 °C. The HeLa (CCL2) cells were purchased from American Type Cell Culture (ATCC) and were cultured in Dulbecco’s modified Eagle’s medium (DMEM; Corning, MT10013CV) supplemented with 10% fetal bovine serum (FBS; Invitrogen, 10082147). Mouse embryonic fibroblast (MEF) cells were a gift from Luke Wiseman and were cultured in DMEM-GlutaMAX^TM^ (Gibco) supplemented with 4mM L-glutamine (Gibco) and 10% FBS (Gibco).

### In situ cryo-correlative light and electron microscopy (cryo-CLEM) and cryo-ET

#### Grid preparation

Gold grids (200 mesh) with holey R1/4 SiO_2_ film (Quantifoil Micro Tools GmbH) were glow-discharged for 30 seconds at 5 mA using a PELCO easiGlow™ Glow Discharge Unit (Ted Pella, Inc.). The glow-discharged grids were then micropatterned to encourage cell growth in the center of grid squares. Briefly, the grids were placed on clean glass coverslips, and a polydimethylsiloxane (PDMS) stencil was placed over them. 10 µL of poly-L-lysine (PLL; Sigma-Aldrich, P6282) was pipetted onto each grid and incubated for 30 minutes in a humid chamber. The grids were washed and incubated with 10 μL of 100 mg/mL polyethylene glycol succinimidyl valerate (PEG-SVA; Laysan Bio Inc.) solution in 0.1 M HEPES buffer, pH 8.5, for 1 hour. After a wash, grids were then photosensitized by adding 4-benzoylbenzyl-trimethylammonium chloride (PLPP) gel (Alvéole, U.S.A.) and photo-micropatterned using a DMi8 microscope (Leica Microsystems) equipped with an Alvéole PRIMO 2 to generate cross patterns with a diameter of 50 µm at the centers of the grid squares. Regions of interest were identified, and patterns were selected using the Leonardo photopatterning software (Alvéole, U.S.A.). Grids were next coated with fibronectin in a 35 mm glass bottom dish (MatTek Life Sciences).

#### Sample preparation

For SNAP-DRP1 and SNAP-DRP1/GFP-MFF samples, HeLa cells were seeded in 3 cm dishes to 70% confluency. The next day, cells were transfected with 0.5 µg of GFP-MFF and/or SNAP-DRP1 plasmids using 5 µL of TurboFect (Thermo Fisher Scientific). After 6 hours in transfection media, cells were washed with DMEM and transferred onto 35 mm glass-bottom dishes containing micropatterned Au SiO_2_-coated R1/4 200 mesh grids (Quantifoil Micro Tools GmbH). For SNAP-DRP1 samples, grids were treated with 200 nM MitoTracker™ Green FM (M7514, Thermo Fisher Scientific) and 2.5 µM SNAP-cell TMR-STAR (S9105S, New England Biolabs) for 20 minutes. For SNAP-DRP1/GFP-MFF samples, grids were treated only with 2.5 µM SNAP-cell TMR-STAR (S9105S, New England Biolabs) for 20 minutes. Next, grids were washed with PBS and left in DMEM for 30 minutes before plunge-freezing to remove excess stain. The grids were plunge-frozen into liquid ethane at -186 °C using an EM GP2 automatic grid plunger (Leica Microsystems) with the following specifications: blot time: 11 seconds, temperature: 37 °C and humidity: 90%. During plunge-freezing, 1 µL of 50X-diluted 1.0 µm crimson (625/645) fluorescent FluoSpheres (Invitrogen, F8816) was added to the grid immediately before blotting with filter paper (SubAngstrom, LFP01). For mNeonGreen-DRP1-K38A samples, MEFs were transfected with 1 µg using Lipofectamine 3000 (Thermo Fisher Scientific). After 4 hours, the media was replaced with DMEM, and after 24 hours, cells were transferred onto Quantifoil (carbon) Au R1/4 200 mesh grids (Quantifoil Micro Tools GmbH). After 24 hours, grids were plunge-frozen in liquid ethane using a Vitrobot Mark IV (Thermo Fisher Scientific) with manual back blotting for 10 seconds. In all cases, the plunge-frozen grids were clipped into CryoFIB AutoGrids (Thermo Fisher Scientific) and stored in liquid nitrogen until further use.

#### Cryo-fluorescence microscopy

For SNAP-DRP1 and SNAP-DRP1/GFP-MFF, fluorescence maps of the plunge-frozen grids were acquired using a Stellaris 5 cryo-confocal laser scanning microscope equipped with a cryo-stage and an HC PL APO 50×/0.9 objective (Leica Microsystems). Briefly, overview images were acquired in widefield mode to map the whole grid. Next, confocal Z-stacks of selected regions were acquired in fluorescence and reflection mode using Tau gating with a 488 nm (501-535 nm emission), 561 nm (571-620 nm emission), and 670 nm (668-673 nm emission) laser line, 0.3 μm spacing spanning ±5-7 μm of the focal plane, and an x/y pixel size of 145 nm. The reflection images were used to correlate with the grid atlas and SEM images for FIB milling. Post-milling fluorescence imaging of lamellae was done using similar parameter settings, except for the laser intensity, which was set to 60 percent, and the z-distance, which was set according to the z-height of each lamella. For mNeonGreen-DRP1-K38A, fluorescence maps of frozen grids were acquired using a Cryo CLEM wide-field microscope with a 40x/0.9 objective (Leica Microsystems) and a 488nm filter, montaging over the full grid with z-stacks with step size 0.2µm covering ±10 µm of the focal plane and x/y pixel size of 130 nm. After TEM data collection, the same grids were imaged again with identical conditions to measure on-lamella fluorescence.

#### Cryo-focused ion beam (cryo-FIB) milling

The grids were loaded onto an Aquilos 2 dual-beam microscope (Thermo Fisher Scientific) maintained at ≤−190 °C for cryo-FIB milling. First, the grids were coated with a layer of organometallic platinum using a gas injection system (GIS) for 30 s and sputter-coated with inorganic platinum for 10 s. For fluorescence-guided milling, the ROIs were identified and marked on the SEM image of the whole grid in the MAPS 3.25 software (Thermo Fisher Scientific). Next, 3D Correlation Toolbox (3DCT) was used to correlate the confocal Z-stack and FIB images to precisely locate the milling position^55^. For fluorescence-independent milling, areas with good ice were marked. At each selected site, tension-relief trenches were milled with a beam current of 1 nA. Subsequently, ∼5 µm-thick lamellae were milled at an angle of 11 degrees. Following this, lamellae were thinned stepwise to ∼1 µm thickness with beam currents of 100–500 pA. Milling progress and lamella integrity were monitored via SEM imaging. Finally, all lamellae were milled and polished to a final thickness of ∼200 nm with a beam current of 50 pA.

#### Tilt series data acquisition

The lamellae were imaged using a Titan Krios G4i transmission electron microscope (Thermo Fisher Scientific) operating at 300 kV, equipped with a K3 direct-electron detector (Gatan Inc.) and a BioQuantum energy filter (Gatan Inc.) at University of Michigan and a Titan Krios G1 transmission electron microscopy (Thermo Fisher Scientific) operating at 300 kV, equipped with a K3 direct-electron detector (Gatan Inc.) and a BioQuantum energy filter (Gatan Inc.) at Scripps Research. Montaged maps were acquired for each lamella at 6500x (13.72 Å/pix) magnification and correlated with confocal data for correlative tilt-series acquisition of mitochondrial constrictions. Movies were collected at a magnification of 53,000× (1.667 Å/pix) operating in super-resolution mode and binned 2×, with 9 frames per tilt. Tilts were collected using SerialEM software v4.1^56^ with a dose-symmetric tilt scheme^57^ and a 3° tilt increment from -60° to +60°, starting from a 11° pretilt. The total dose per tilt series was 140-160 e^−^/Å^2^.

### Tomogram reconstruction and segmentation

For tilt series preprocessing, motion correction and contrast transfer function (CTF) estimation were performed using WarpTools v2.0.0 (https://doi.org/10.5281/zenodo.13982246). Subsequently, motion-corrected tilts were aligned while excluding poorly aligned tilts in batch mode via patch tracking using a custom bash script and, if required, manually optimized in IMOD v4.11.25^58^. The resulting alignment files were imported into Warp. Tomograms were then reconstructed using WarpTools with 4× binning, resulting in a pixel size of 6.67 Å. The tomograms were segmented using Membrain-Seg^59^ to segment cellular membranes. The traced volumes were imported into AMIRA (Thermo Fisher Scientific) for manual curation. Cytoskeletal filaments were segmented using the “Cylinder Correlation” module in Amira. Next, smooth surfaces were generated from the segmented labels. These surfaces were imported into ChimeraX^60^ for final rendering using the AtriaX v0.6.0 plugin^61^.

### Surface morphometric analysis

Segmented membrane surfaces were converted into triangle mesh models using Surface Morphometrics v1.2^41^, with isometric triangles with a target area of 1 nm^2^. Surface normal angles and curvatures were refined using pycurv^62,63^. Surface morphometrics software was then used to calculate distances and orientations. Meshes were split into connected components, then the distances between neighboring components were measured, and constriction sites were automatically segmented based on intercomponent distances below set thresholds of 50 nm or 200 nm for tight and loose constriction, respectively. The diameter of constrictions was estimated as double the inverse of the vector-voted curvedness quantity. Surface visualizations were completed in ParaView v5.11.2^64^. All statistics were calculated using a Mann-Whitney U test using the statistics library built into surface morphometrics. For curvature analysis, all quantifications were done with the curvedness statistic, which captures the unsigned magnitude of curvature via the following formula, where κ_1_ and κ_2_ are the principal components of curvature:

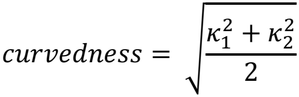

