## Supplementary information for "Cellular cryo-electron tomography reveals DRP1 assembly- and activity-dependent remodeling of mitochondrial constrictions"

[#] To whom correspondence should be addressed: Shyamal Mosalaganti (mosalaga@umich.edu); Danielle A. Grotjahn (grotjahn@scripps.edu); Benjamin A. Barad (barad@ohsu.edu)


This file includes:

Extended Data Figs. 1-6

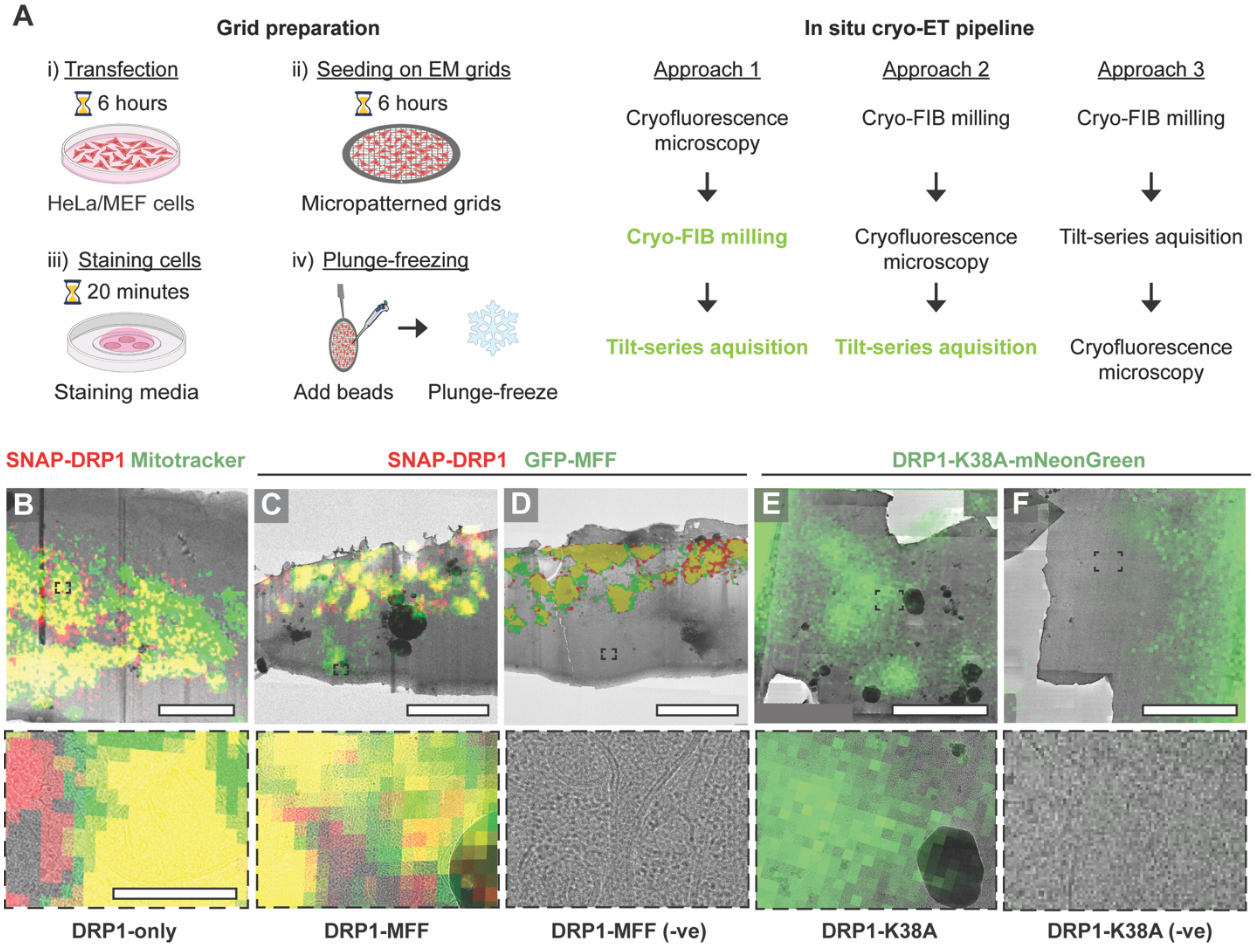


**Extended Data Fig. 1: Experimental workflow for in situ cryo-ET of DRP1-associated mitochondrial regions.** (**A**) Schematic of the grid preparation workflow (left) and three correlative approaches (right) used in this study. HeLa or MEF cells were transfected and incubated for 6 hours before seeding onto micropatterned electron microscopy (EM) grids. Cells were allowed to attach and grow on grids for 6 hours. The HeLa cells were stained for 20 minutes with MitoTracker and/or SNAP-cell TMR-STAR dye. Fluorescent beads were added to the grids before plunge-freezing in liquid ethane. Prepared grids were processed using one of the three approaches for *in situ* cryo-ET data collection. The bold green text represents a fluorescence-guided step of the *in situ* cryo-ET data collection pipeline. **(B)** Representative TEM image (top) of the cryo-FIB milled lamella of the DRP1-only dataset, overlaid with SNAP-DRP1 (red) and Mitotracker (green) fluorescence. A black dashed box marks the tilt-series collection site, where SNAP-DRP1 and Mitotracker fluorescence signals colocalized. The enlarged view of the tilt-series collection site with overlaid fluorescence signals is shown at the bottom. **(C, D)** Representative TEM image (top) of the cryo-FIB milled lamella showing the tilt-series collection site (dashed box) for the DRP1-MFF (C) and DRP1-MFF (-ve) (D) datasets, overlaid with SNAP-DRP1 (red) and GFP-MFF (green) fluorescence. A zoomed-in view of the tilt-series collection site with overlaid fluorescence signals is shown at the bottom. **(E-F)** Representative TEM image (top) of the cryo-FIB milled lamella showing the tilt-series collection site (dashed box) for the DRP1-K38A (E) and DRP1-K38A (-ve) (F) datasets, overlaid with mNeonGreen-DRP1-K38A- (green) fluorescence. An enlarged view of the tilt-series collection site with overlaid fluorescence signals is shown at the bottom. Scale bar: 5 µm (top), 1 µm (bottom).

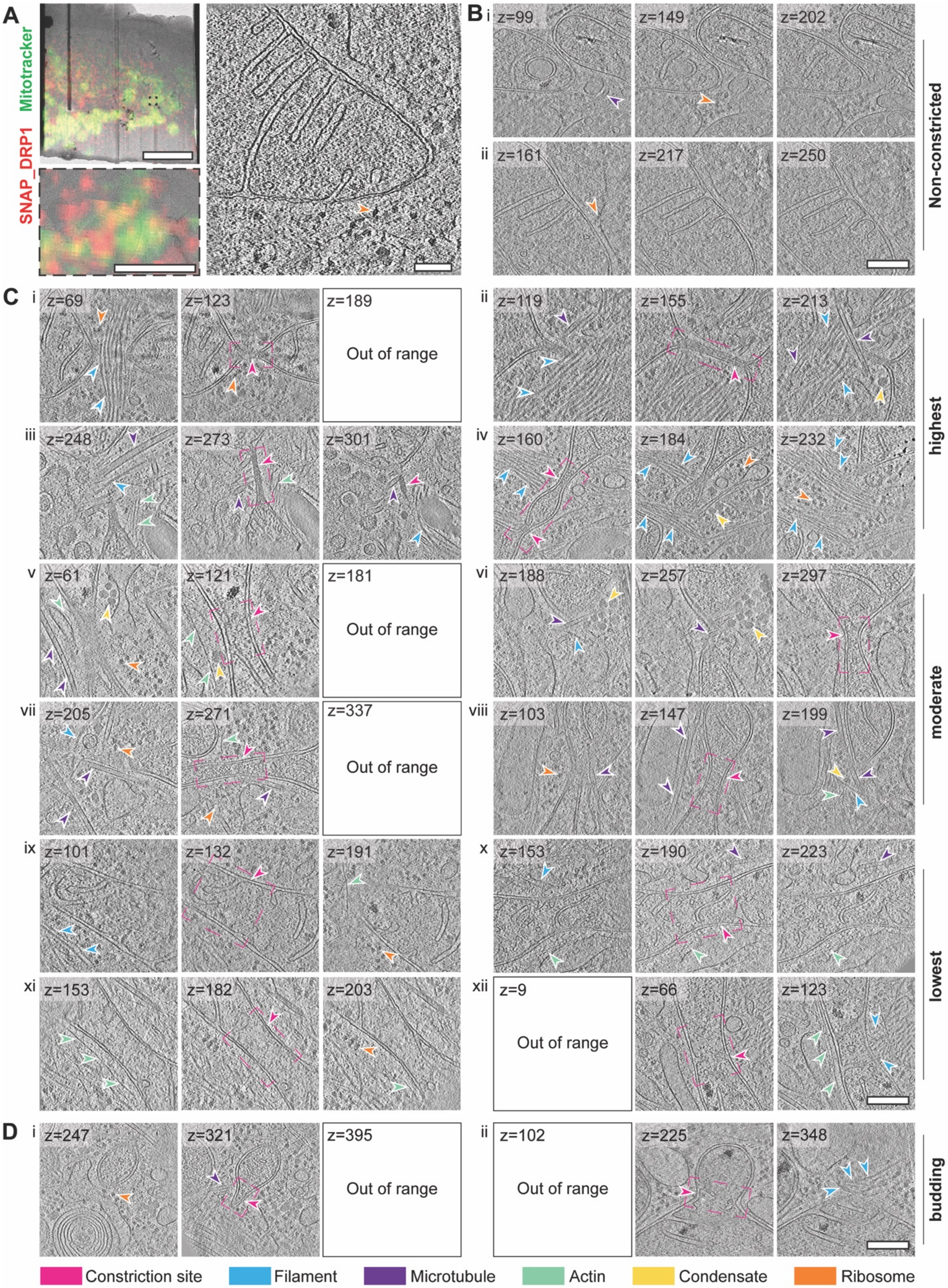

A
SNAP_DRP1 Mitotracker
B
i
z=99
z=149
z=202
ii
z=161
z=217
z=250
Non-constricted
C
i
z=69
z=123
z=189
Out of range
ii
z=119
z=155
z=213
iii
z=248
z=273
z=301
iv
z=160
z=184
z=232
highest
v
z=61
z=121
z=181
Out of range
vi
z=188
z=257
z=297
vii
z=205
z=271
z=337
Out of range
viii
z=103
z=147
z=199
moderate
ix
z=101
z=132
z=191
x
z=153
z=190
z=223
xi
z=153
z=182
z=203
xii
z=9
Out of range
z=66
z=123
lowest
D
i
z=247
z=321
z=395
Out of range
ii
z=102
Out of range
z=225
z=348
budding
Constriction site
Filament
Microtubule
Actin
Condensate
Ribosome

**Extended Data Fig. 2: DRP1-associated mitochondrial regions with varying degrees of constriction. (A)** Representative example of a non-constricted mitochondrial region associated with SNAP-DRP1 fluorescence signal. The top left shows a TEM image of the cryo-FIB milled lamella showing the tilt-series collection site (dashed box), overlaid with SNAP-DRP1 (red) and Mitotracker (green) fluorescence. The bottom left shows a zoomed-in view of the tilt-series collection site, with overlaid fluorescence signals. The right shows a z-slice of the reconstructed tomogram from the tilt-series collected at the site shown on the left. Scale bar: 5 µm (top left), 1 µm (bottom left), 100 nm (right). **(B)** Representative z-slices of tomograms with SNAP-DRP1-associated non-constricted mitochondria. **(C)** Representative z-slices of tomograms showing mitochondrial regions with the highest (~40 nm; top), moderate (~80 nm; middle), and the lowest (~150 nm; bottom) degree of constriction. **(D)** Representative z-slices of tomograms showing mitochondrial budding sites. For all z-slices, arrowheads show cellular features colored as per the legends shown at the bottom. Pink arrowheads and dashed boxes mark the constricted mitochondrial region. Scale bars: 200 nm (B-D).

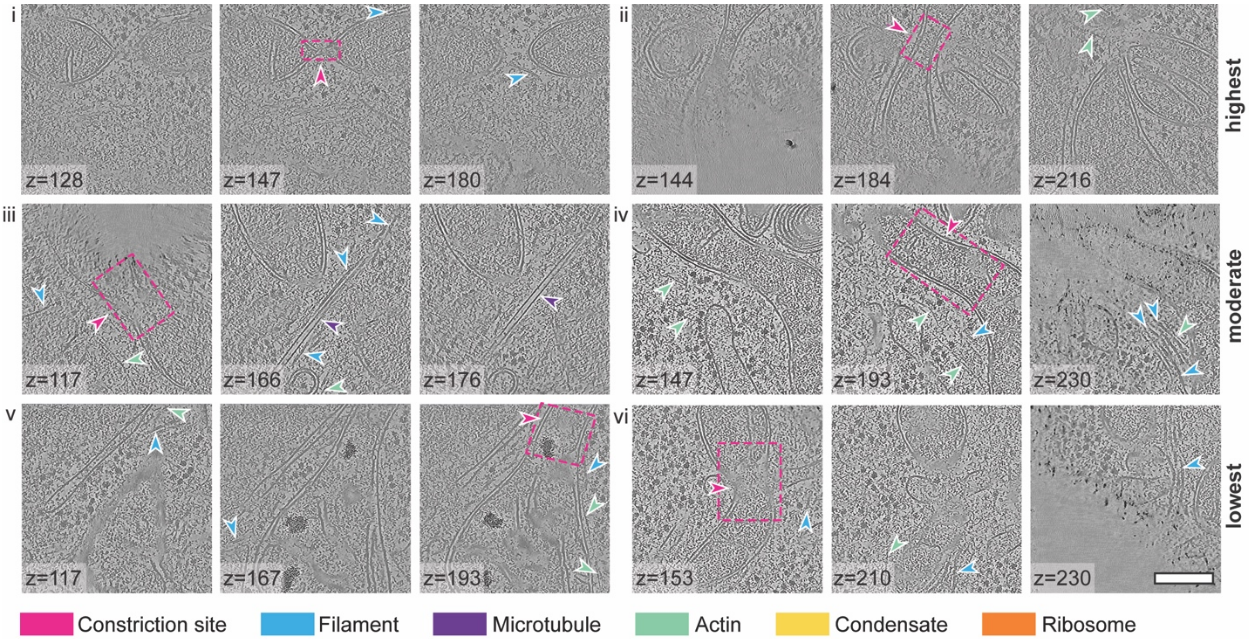


**Extended Data Fig. 3: DRP1-K38A-associated mitochondrial regions with varying degrees of constriction.** Representative z-slices of tomograms showing mitochondrial regions with the highest (~40 nm) (top), moderate (~80 nm) (middle), and the lowest (~150 nm) (bottom) degree of constriction. Arrowheads show cellular features colored as per the legends shown at the bottom. Pink arrowheads and dashed boxes mark the constriction. Scale bars: 200 nm.

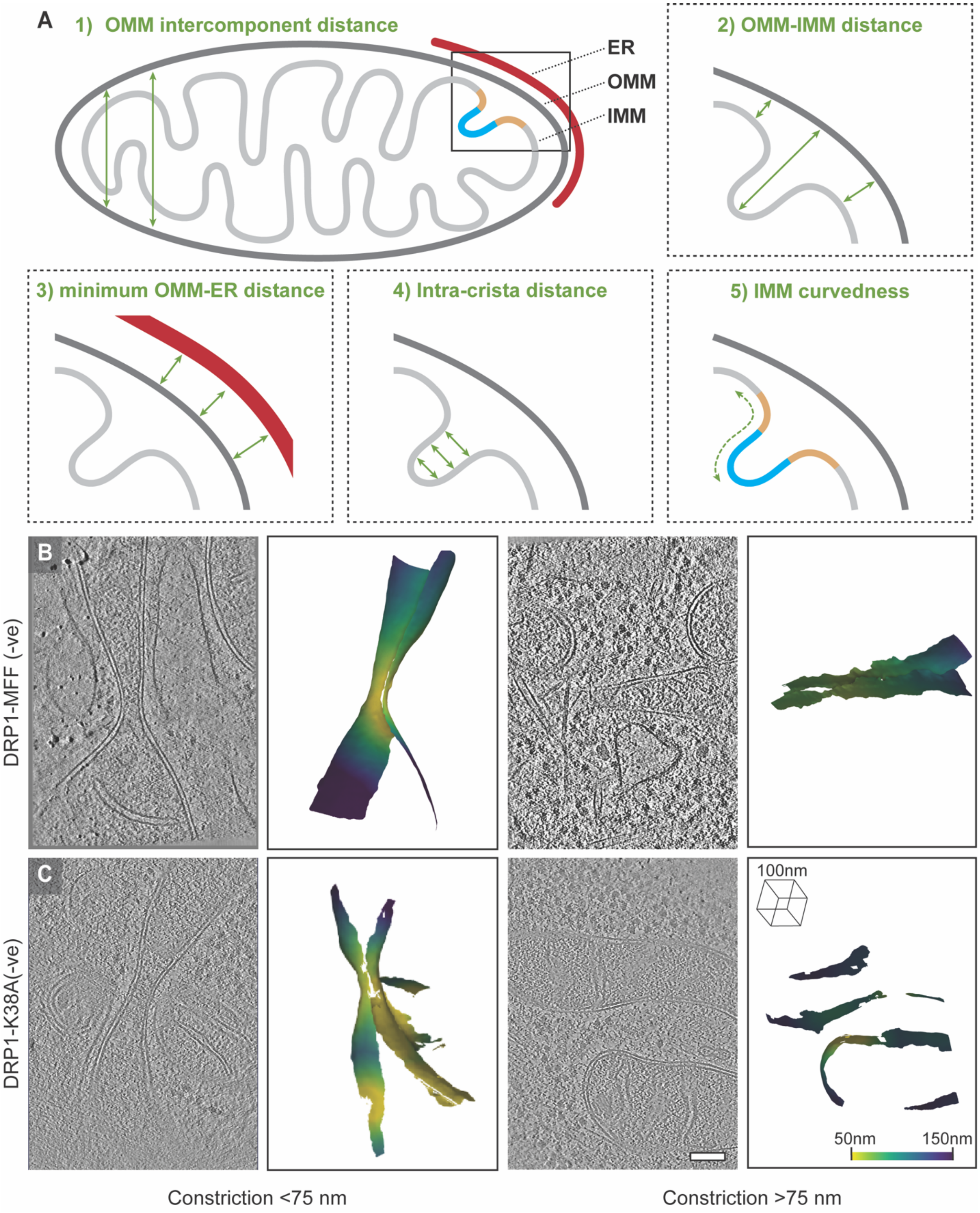


**Extended Data Fig. 4: Surface morphometric analysis of mitochondrial constriction for DRP1-MFF (-ve) and DRP1-K38A (-ve) datasets. (A)** Schematic representation of the five morphometric parameters used to characterize mitochondrial ultrastructure: (1) OMM intercomponent distance, measuring the separation between opposing outer mitochondrial membrane (OMM) surfaces; (2) OMM-IMM distance, measuring the spacing between the outer and inner mitochondrial membranes; (3) minimum OMM-ER distance, measuring the minimum distance between the OMM and ER; (4) intra-crista distance, measuring the spacing between opposing cristae membranes; and (5) IMM curvedness, quantifying the curvature of the inner mitochondrial membrane. Regions of IMM colored in blue and orange show the cristae membrane and cristae junction, respectively. **(B-C)** Representative tomogram z-slice and its corresponding OMM surface overlaid with OMM intercomponent distance measurements for highly constricted (constriction less than 75 nm) (left) and least constricted (constriction more than 75 nm) (right) mitochondria for DRP1-MFF (-ve) (B) and DRP1-K38A (-ve) (C) datasets. Scale: 100 nm. The colored scale at the bottom right in (C) indicates the OMM intercomponent distance.

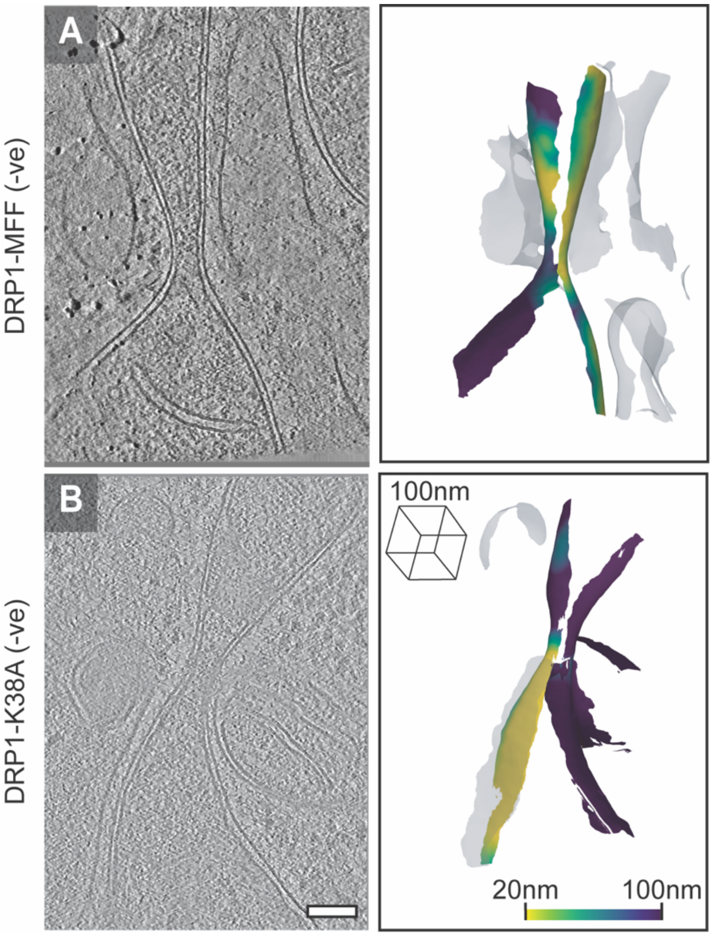


**Extended Data Fig. 5: Surface morphometric analysis of minimum OMM-ER distance for DRP1-MFF (-ve) and DRP1-K38A (-ve) datasets. (A, B)** Representative tomogram z-slice (left) and the corresponding OMM surface overlaid with minimum OMM-ER distance measurements (right) for DRP1-MFF (-ve) (A) and DRP1-K38A (-ve) (B) datasets. The segmented ER membrane surfaces are shown in gray. Scale: 100 nm. The colored scale at the bottom right in (B) indicates the minimum OMM-ER distance.

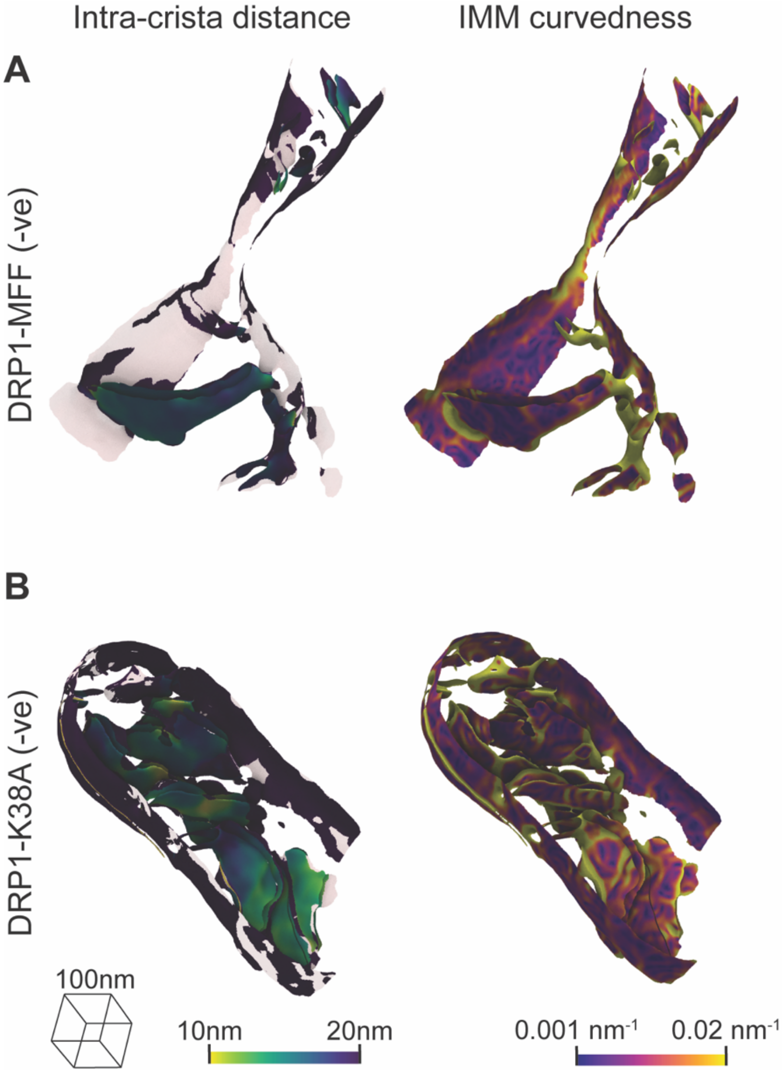


**Extended Data Fig. 6: Surface morphometric analysis of IMM morphology for DRP1-MFF (-ve) and DRP1-K38A (-ve) datasets. (A, B)** IMM surfaces overlaid with measured intra-crista distances (left) and IMM curvedness (right) for DRP1-MFF (-ve) (A) and DRP1-K38A (-ve) (B) datasets. The colored scale at the bottom in (B) indicates intra-crista distance (left) and IMM curvedness (right).
